# Deep mutational scanning of *CYP2D6* characterizes single variants and supports multiplicative modeling of complex alleles

**DOI:** 10.64898/2026.12.20.775659

**Authors:** Gabrielle M. Ferra, Soyeon Showman, Lai Hong Wong, Renee C. Geck, Clara J. Amorosi, Katherine A. Sitko, Matthew G. McDonald, Nicholas A. Popp, Allan E. Rettie, Douglas M. Fowler, Kelley Harris, Maitreya J. Dunham

**Affiliations:** Department of Genome Sciences, University of Washington, Seattle, WA, 98195, USA; Department of Medicinal Chemistry, University of Washington, Seattle, WA, 98195, USA; Department of Bioengineering, University of Washington, Seattle, WA, 98195, USA; Brotman Baty Institute for Precision Medicine, Seattle, WA, 98195, USA; Biology Department, Gonzaga University, Spokane, WA, 99258, USA

## Abstract

The *CYP2D6* pharmacogene, which encodes a cytochrome P450 enzyme, is responsible for metabolizing about 25% of common drugs, including SSRIs, beta-blockers, and opioids. Genetic variation in *CYP2D6* can cause poor or ultrarapid drug metabolism, leading to treatment failure or severe adverse drug reactions such as opioid overdose. However, most *CYP2D6* variants remain uncharacterized with unknown functional consequences, limiting clinical guidance. To address this gap, we performed a deep mutational scan (DMS) of *CYP2D6* in *Saccharomyces cerevisiae* using click-seq, a multiplexed assay that uses an activity-based fluorophore-binding probe to measure relative CYP2D6 enzyme activity. We measured activity scores for 4,863 of the possible 9,940 missense variants of *CYP2D6*, along with 112 nonsense, 98 synonymous, and 489 frameshift variants. Click-seq activity scores were concordant with established PharmVar functional annotations for all 12 scored star alleles defined by a single protein-altering variant, and we assigned functional classifications to 18 previously unannotated star alleles. In addition, we analyzed 1,186 complex alleles containing two variants *in cis* and found that their functional effects are consistent with a simple multiplicative model of their constituent single variant scores. Finally, we individually engineered and assayed nine *CYP2D6* star alleles carrying two amino acid substitutions *in cis* using the fluorogenic substrate EOMCC, characterizing six complex alleles lacking established clinical function assignments and revealing substrate-dependent increased activity for *CYP2D6*53.* Because most *CYP2D6* alleles in human populations carry multiple variants *in cis*, demonstrating that complex allele function can be approximated from single variant measurements provides a valuable framework and experimental resource for pharmacogenomic interpretation.

## Introduction

Pharmacogenomics (PGx), the study of how genetic variation influences variable drug responses (VDRs), is central to precision medicine. Failing to account for interindividual variability in drug metabolism causes reduced efficacy and serious adverse drug reactions (sADRs), which account for over 100,000 deaths annually and 6-7% of hospitalizations in the United States^1–3^. Historically, underrepresentation of diverse populations in clinical research has further compounded disparities in treatment outcomes^4^. Although > 98% of individuals carry at least one actionable pharmacogenetic variant, averaging three per person^5^, most observed variants are unlikely to be captured in clinical trials, therefore remaining variants of uncertain significance (VUSs)^6,7^. This knowledge gap highlights the need for scalable approaches to characterize the functional consequences of pharmacogenetic variation.

*CYP2D6* is a pharmacogene located on chromosome 22 (Chr22q13.1), adjacent to the pseudogenes *CYP2D7* and *CYP2D8*^8^. It is a member of the *CYP* gene family and encodes a cytochrome P450 enzyme that plays a key role in drug metabolism. This gene family is made up of 57 functional *CYP* pharmacogenes, which are responsible for metabolizing 73% of drugs, as well as 58 pseudogenes^9^. Although CYP2D6 comprises only ∼2% of CYP expression in the human liver^10^, it is responsible for metabolizing ∼25% of commonly prescribed drugs including tricyclic antidepressants, SSRIs, opioids, antiemetics, antiarrhythmics, beta blockers, antihistamines, as well as antivirals, procarcinogens, and neurotoxins^11^.

The Clinical Pharmacogenetics Implementation Consortium (CPIC) classifies predicted CYP2D6 metabolic phenotypes into four groups: poor metabolizers (PM), intermediate metabolizers (IM), normal metabolizers (NM), and ultrarapid metabolizers (UM). These phenotypes are inferred from an individual’s *CYP2D6* genotype by assigning activity values to individual alleles based on their functional classifications and summing these values while accounting for gene copy number^12^. Importantly, variants that reduce CYP2D6 function can affect drug metabolism even in the presence of a normal-function allele^13^. For example, an individual carrying one normal-function allele and one no-function allele is classified as an IM^12^, highlighting the importance of characterizing the functional effects of individual alleles. PM individuals exhibit little to no CYP2D6-mediated metabolism, whereas UMs exhibit increased metabolic capacity, which can have severe clinical consequences. For example, UMs can rapidly convert standard doses of prodrug opioids such as codeine into morphine, leading to opioid intoxication and overdose^14^. Thus, determining a patient’s *CYP2D6* genotype is critical for reducing the risk of sADRs and for selecting an effective therapy for that individual.

*CYP2D6* “star alleles” refer to *CYP2D6* alleles observed in human populations and catalogued by the Pharmacogene Variation Consortium (PharmVar). For example, *CYP2D6*2* represents a haplotype with two single nucleotide variants (single variants) *in cis* (NP_000097.3:p.[R296C;S486T]). Population frequencies of *CYP2D6* star alleles vary substantially across global ancestries^11^. This variation is particularly evident for *CYP2D6*10* (p.[P34S;S486T]), a decreased-function allele that has a minor allele frequency of approximately 45% in individuals of East Asian ancestry but less than 5% in individuals of European ancestry. Similarly, the decreased-function allele *CYP2D6*17* (p.[T107I;R296C;S486T]) is present at a frequency of ∼20% in individuals of African ancestry and ∼18% in African American populations, yet occurs at a frequency of < 5% in most other groups. This striking population-specific variation in *CYP2D6* star allele frequencies highlights why characterizing the functional consequences of *CYP2D6* variants is essential for accurate genotype interpretation and the clinical implementation of pharmacogenomics. As the discovery of new *CYP2D6* haplotypes continues to outpace conventional functional characterization, deep mutational scanning (DMS) has been proposed as a promising approach to address this gap^15^.

To measure the functional effects of *CYP2D6* variants, we conducted a deep mutational scan (DMS) of CYP2D6 enzyme activity using the multiplexed click-seq assay in *Saccharomyces cerevisiae*^16^. Click-seq builds upon earlier activity-based protein profiling (ABPP) approaches developed to characterize the enzymatic activity of cytochrome P450 proteins^17,18^. A fluorophore is then attached to the probe, and the resulting fluorescence intensity reflects the relative enzymatic activity of each variant. Using click-seq, we generated enzyme activity scores for 4,863 of the possible 9,940 missense variants in *CYP2D6*, as well as 112 nonsense, 98 synonymous, and 489 frameshift variants. In addition, we examined how combinations of single variants interact by functionally profiling complex alleles with two single variants *in cis*, including variants unintentionally generated during *CYP2D6* library construction and subsequently carried through the click-seq pipeline, as well as nine complex *CYP2D6* star alleles reported by the Pharmacogene Variation Consortium (PharmVar).

To directly study the nine complex star alleles, which were not present in our *CYP2D6* library, we constructed plasmids containing the complex star alleles reported in PharmVar along with alleles containing each constituent single variant, transformed them into yeast, and measured enzyme activity using EOMCC (7-ethyloxymethyloxy-3-cyanocoumarin), a fluorogenic substrate metabolized by CYP enzymes. Because most *CYP2D6* variants observed in human populations are complex and composed of multiple single variants *in cis*, establishing whether the effects of complex alleles can be predicted from single variant data is critical for improving genotype interpretation. Ultimately, functionally characterizing *CYP2D6* variation at scale moves the field closer to being able to use pharmacogenomic information to guide safer and more effective drug dosing.

## Materials and Methods

### *CYP2D6* variant library construction and expression in *S. cerevisiae*

A site-saturation mutagenesis *CYP2D6* library was constructed using an inverse PCR-based approach^19^ from an *S. cerevisiae*-codon optimized synthetic *CYP2D6* template sequence (optimized from NM_000106.6 to encode NP_000097.3, UniProt: P10635, which is herein referred to as the reference sequence) synthesized by Integrated DNA Technologies (IDT) and cloned into the pHSG298 vector. Oligonucleotide primer pairs containing degenerate NNK codons at individual residue positions were used to generate mutagenized PCR products with KAPA HiFi DNA polymerase (KAPA Biosystems KK2601). PCR products were verified by agarose gel electrophoresis, quantified by Qubit fluorometry (Life Technologies), and pooled at equimolar ratios into six sub libraries, each representing variants across 96 residues, with the exception of one sub library containing 17 residues.

Each sub library was treated with T4 polynucleotide kinase and ligated using T4 DNA ligase (New England Biolabs) prior to transformation into electrocompetent *Escherichia coli* cells (New England Biolabs C2989K). Plasmid DNA from randomly selected bacterial clones was isolated and Sanger sequenced to verify mutagenesis. The pooled library was subsequently subcloned into a low-copy p41K*GAL1* expression vector containing a *GAL1* promoter, HA tag, and *CYC1* terminator sequences. Variants were barcoded using random 18-bp sequences introduced downstream of the *CYP2D6* coding region by Gibson assembly^20^. Barcoded constructs were verified by Sanger sequencing, and deep sequencing of the final pooled library using previously described barcode amplification primers^16^ identified approximately 2.32 × 10⁵ unique barcodes.

The barcoded *CYP2D6* library was transformed into a humanized yeast strain, an S288C derivative (YMD4256 *MATa ura3Δ0::pGPD-MYC-hb5_URA3 leu2-1 his3Δ1 trp1Δ63 HAP1+ pep4Δ0 prb1Δ0 HO::pGAL1-hCPR-FLAG_TRP1*)^16^, using a standard high-efficiency lithium acetate/single-stranded carrier DNA/polyethylene glycol (LiAc/SS-DNA/PEG) transformation protocol^21^. Independent transformations were pooled to generate a library stock with an OD₆₀₀ of 10, corresponding to an estimated average six-fold cellular coverage per barcoded variant, assuming one plasmid variant per yeast cell and comparable growth rates across variants. Library stocks were stored at -80°C in 25% (v/v) glycerol.

### PacBio library generation and sequencing

Plasmid DNA was extracted from pooled yeast libraries and prepared for PacBio sequencing using the standard PacBio library preparation protocol (Pacific Biosciences, Menlo Park, CA) with minor modifications. Briefly, 2 μg of plasmid DNA was digested with SpeI-HF and PspXI restriction enzymes and purified using AMPure beads at a 1:1 bead-to-DNA ratio. Following end repair and blunt-end adapter ligation according to the manufacturer’s protocol, the library underwent two additional rounds of restriction digestion to remove residual plasmid backbone contamination. Libraries were subsequently purified three consecutive times using AMPure beads at a 0.6:1 bead-to-DNA ratio. Library size and purity were confirmed using a TapeStation system (Agilent Technologies) prior to sequencing. The original *CYP2D6* variant library was sequenced on two SMRT Cells using a PacBio Sequel instrument with v2.1 chemistry, yielding 519,931 circular consensus sequencing (CCS) reads. The fill-in library was sequenced on an additional SMRT Cell using v3.0 chemistry, yielding 459,727 CCS reads. The combined dataset comprised 979,658 CCS reads with a median read length of 1,646 bp. See below for information about sequencing data analysis.

### Microbial growth and CYP2D6 induction in yeast

*E. coli* strains used for plasmid propagation were cultured at 37°C in Luria-Bertani (LB) medium supplemented with 100 μg/mL ampicillin. Yeast strains were maintained at 30°C in yeast peptone dextrose (YPD) medium containing 1% yeast extract, 2% peptone, and 2% glucose (w/v).

For expression of *CYP2D6* constructs, single yeast colonies were inoculated into 5 mL YPD medium supplemented with 200 μg/mL G418 and grown overnight at 30°C with rotation. The following morning, 50 μL of overnight culture was transferred into 4 mL yeast extract peptone (YEP) medium containing 2% (w/v) raffinose and 200 μg/mL G418 and incubated for approximately 7 hours. To induce CYP2D6 expression from the *GAL1* promoter, cultures were diluted to an OD₆₀₀ of 0.0125 in fresh YEP medium supplemented with 2% (w/v) galactose and 200 μg/mL G418 and grown for approximately seven doublings to mid-log phase (OD₆₀₀ ≈ 1.6).

### Activity-based probe labeling of CYP2D6 enzymatic activity

CYP2D6 enzymatic activity was probed using a click chemistry-compatible ticlopidine 5′-carboxypropargyl amide probe (Tic-1P-ABP), as previously described^22^. This probe selectively labels catalytically active CYP2D6 enzymes expressed in yeast with minimal off-target labeling of endogenous proteins.

For each reaction, 1 OD₆₀₀ unit of yeast culture was harvested by centrifugation at 1,540 × *g* for 2 min and washed with 0.5 mL PBS. Pellets were resuspended in 100 μL PBS containing 0.1% (w/v) saponin and pre-incubated with 2 mM NADPH (Sigma-Aldrich, Cat. No. N1630) at 37°C for 20 min. Samples, excluding no-probe controls, were treated with 10 μM Tic-1P-ABP and incubated at 37°C for 24 h with rotation to enable activity-dependent probe labeling.

Following labeling, cells were collected by centrifugation at 1,540 × *g* for 2 min and washed three times with 0.5 mL PBS. Cells were resuspended in 100 μL PBS containing 0.1% saponin and incubated at room temperature for 20 min. To append a fluorophore by copper-catalyzed azide-alkyne cycloaddition (CuAAC), 100 μL of a 2× click chemistry labeling buffer was added to each sample. The labeling buffer contained 10 μM CF488A picolyl azide (Biotium, Cat. No. 92187), 2 mM CuSO₄ (Sigma-Aldrich, Cat. No. C8027), 4 mM THPTA (tris-hydroxypropyltriazolylmethylamine; Sigma-Aldrich, Cat. No. 762342), and 6 mM sodium ascorbate (Sigma-Aldrich, Cat. No. A7631).

Samples were vortexed briefly and incubated in the dark at room temperature for 30 min. Labeled cells were washed five times with 0.5 mL PBS by centrifugation at 1,540 × *g* for 2 min each. Final pellets were resuspended in 0.5 mL PBS, and 275 μL of the suspension was diluted into 725 μL PBS. Samples were sonicated in a water bath using a microtip probe at amplitude 5 for ten 1-second pulses to reduce cell aggregation prior to flow cytometry.

### FACS-based deep mutational scan

To evaluate enzymatic activity across the *CYP2D6* variant library, control strains expressing the codon-optimized reference sequence (p.=), p.P34S, or p.C443H CYP2D6 and the pooled barcoded variant library were induced and labeled using the Tic-1P-ABP assay as described above. For pooled library samples, induction cultures were scaled to 25 mL with shaking. Two biological replicate samples were collected from the variant library.

Labeled cells were analyzed and sorted on a BD FACSAria III flow cytometer (BD Biosciences). The fluorophore was excited using a 488 nm laser, and fluorescence emission was detected using a 505 nm long-pass filter and a 530/30 nm bandpass filter. Gating thresholds were established using fluorescence distributions from control strains. Four fluorescence gates were defined to collect 15.5%, 24.4%, 25.6%, and 29.5% of the total library population from highest to lowest fluorescence intensity (Figure S1). Sorted populations were collected into 5 mL tubes, pelleted by centrifugation, and stored at −20°C prior to DNA extraction and sequencing library preparation.

### Barcode sequencing and UMI library preparation

Plasmid DNA was isolated from sorted yeast populations using the Zymoprep Yeast Plasmid Miniprep I Kit (Zymo Research, Cat. No. D2001). To assess technical reproducibility, DNA from each sort gate was divided into two independent PCR reactions.

To amplify barcode regions and incorporate an 18-base unique molecular identifier (UMI), samples were amplified using primers CJA120 and CJA124 (Table S1) with 2× KAPA2G Robust HotStart ReadyMix. PCR conditions consisted of an initial denaturation at 95°C for 3 min; two cycles of 95°C for 20 sec, 60°C for 15 sec, and 72°C for 30 sec; followed by a final extension at 72°C for 1 min. PCR products were purified using AMPure XP magnetic beads (Beckman Coulter, Cat. No. A63880) at a 1:1 bead-to-sample ratio.

Purified amplicons were subjected to a second PCR using indexed primers (forward: CJA135, CJA139, CJA144, or CJA145; reverse: TEN_seq_R33a through R40a; Table S1) to enable multiplexed sequencing. Reactions were performed in the presence of 0.5× SYBR Green (Roche, Cat. No. 04707516001) and monitored in real time using a MiniOpticon thermal cycler (Bio-Rad). Thermal cycling consisted of an initial denaturation at 95°C for 3 min followed by up to 30 cycles of 95°C for 20 sec, 65°C for 15 sec, and 72°C for 30 sec. Reactions were terminated once fluorescence reached approximately 1.5 relative fluorescence units (RFUs).

Final PCR products were purified using AMPure XP beads, gel extracted using the QIAquick Gel Extraction Kit (QIAGEN), quantified using a Qubit fluorometer (Thermo Fisher Scientific), and pooled at equimolar ratios for sequencing on an Illumina NextSeq 500 instrument. Click-seq replicates were highly correlated (Pearson’s *r* = 0.812, Figure S2).

### Click-seq library sequence analysis

To remove PCR duplicates and accurately count variant representation, we used the FASTX-Toolkit (version 0.0.14) to extract barcodes (BCs) from Read 1 and unique molecular identifiers (UMIs) from Read 2 of paired-end FASTQ files. The BC and UMI sequences were then merged and filtered to retain only high-quality reads (minimum base quality Q20). Unique BC+UMI pairs were isolated using sort | uniq -c, representing distinct original molecules. A new FASTQ file was generated from these unique sequences. Finally, we quantified how many unique UMIs were associated with each barcode and outputted per-sample barcode counts into CSV files for downstream analysis. We used Pacybara^23^ to construct the barcode-variant map, which linked each barcode to its corresponding set of variants, including single, double, and higher-order substitutions, as well as insertions, deletions, and frameshift variants. Pacybara was configured to identify 18-bp degenerate barcodes (BARCODE = NNNNNNNNNNNNNNNNNN), with the open reading frame spanning nucleotide positions 54-1544 of the amplicon (ORFSTART = 54, ORFEND = 1544). The maximum number of low-quality bases permitted per barcode was five (MAXQDROPS = 5), and the minimum average barcode quality score was 62 (MINBCQ = 62). Barcode clustering was performed using upstream barcodes (CLUSTERMODE = uptag), allowing a maximum of two errors between barcode reads (MAXDIFF = 2). Cluster merging required a minimum Jaccard coefficient of 0.2 (MINJACCARD = 0.2) and at least one shared variant (MINMATCHES = 1). The minimum quality score required to accept a variant base call based on a single read was set to 67 (MINQUAL = 67). We used the soft-filtered version of the resulting barcode-variant map for the analysis of single and frameshift variants. Following Pacybara processing and soft filtering, 110,438 unique barcode clusters were recovered, with a mean coverage of 4.13 CCS reads per cluster and a median coverage of three CCS reads per cluster (interquartile range: 2-5 reads). All retained clusters were supported by at least two CCS reads. Unless otherwise specified, this analysis was performed on single and frameshift variants. The approach used to analyze variants with multiple single variants *in cis* is described in a separate section.

For each of the click-seq replicates, barcode counts were merged with their corresponding variant annotations, and the abundance of each variant was recorded across four fluorescence-activated cell sorting (FACS) bins representing different activity levels. These counts were normalized to the total number of variant reads across all bins to obtain bin-specific frequencies. We applied two filters to remove low-confidence data: (1) variants were required to have a cumulative frequency of at least 1 × 10⁻⁵ across all four fluorescence bins within each replicate, and (2) only variants observed in both replicates were retained. These filter values were selected for optimal separation of the nonsense and synonymous score distributions (Figure S3). To calculate activity scores, we computed a weighted average of the bin frequencies using empirically optimized weights (w₁ = 0.05, w₂ = 0.2, w₃ = 0.25, w₄ = 1) to emphasize the most informative bins. These weights were derived by maximizing the correlation (R² = 0.986) between click-seq scores and independently measured activity scores for a panel of benchmark variants of *CYP2C9*^16^.

After applying the weights, variant scores were normalized relative to the distributions of synonymous and nonsense variants to produce interpretable activity scores. More specifically, the weighted average of each variant was normalized independently for each replicate by subtracting the median weighted average of nonsense variants and dividing by the difference between the median weighted averages of synonymous variants and nonsense variants occurring before amino acid position 441. This normalization centered the nonsense and synonymous variant distributions at 0 and approximately 1, respectively, providing reference points for no function and normal function. Final variant activity scores were obtained by averaging the normalized scores across replicates.

Variants were assigned functional activity classifications based on how their scores and confidence intervals compared to the distributions of the synonymous and nonsense variants, using terminology in accordance with consensus terms for allele functional status from CPIC^24^. A variant was classified as **no function** if both its score and upper confidence interval fell below the 95th percentile of the nonsense variant distribution (0.33). If only the score (but not the full confidence interval) fell below this threshold, the variant was classified as **possibly no function**. Similarly, a variant was considered **decreased function** if its score and upper confidence interval were both below the 5th percentile of the synonymous distribution (0.74), and **possibly decreased** if only the score fell below this cutoff. A variant was classified as **normal function** if both its score and lower confidence interval were above the 5th percentile of the synonymous distribution (0.74), and **possibly normal** if only the score exceeded this threshold. Finally, a variant was labeled **increased function** if both its score and lower confidence interval were above the 95th percentile of the synonymous distribution (1.30). We note that the FACS bin definitions were optimized for distinguishing loss-of-function variants rather than enhanced activity, and as such, we may have reduced sensitivity for detecting increased function variants.

### Structural mapping of click-seq activity scores

Click-seq activity scores for missense and nonsense variants were visualized in a heatmap across CYP2D6 residue positions. A linear secondary-structure schematic was generated from the helix and sheet annotations of the CYP2D6 crystal structure (PDB: 2F9Q). Mean activity scores were calculated for each residue position across missense, synonymous, and frameshift variants and mapped onto chain A of the crystal structure using PyMOL. Resolved residues without activity score data were shown in gray. To identify residues most sensitive to mutational perturbation, mean activity scores were also evaluated for positions with at least 11 scored variants across these three variant classes.

### Comparison of click-seq activity scores with human genetic variation

*CYP2D6* core star allele definitions and associated functional annotations were obtained from PharmVar on December 17, 2026. Alleles with a single amino acid substitution, premature stop codon, or frameshift as their defining protein-level consequence were retained for comparison with click-seq functional classifications. Population allele frequencies were obtained from gnomAD v4.0.0. Protein-level variant identifiers were standardized and matched to the click-seq dataset to compare experimental activity scores with population allele frequencies.

### Click-seq complex variant analysis

In addition to single amino acid substitutions, the click-seq library and corresponding Pacybara mapping also included complex variants with two single variants *in cis* (Figure S4). To analyze these variants, we followed the same general workflow used for single variants, except that we used the filtered version of the Pacybara barcode-variant map and applied a minimum cumulative frequency cutoff of 8.231 × 10⁻⁵ across all four FACS bins within each replicate. This value was chosen to match the minimum read count threshold used for single variants (48.76 reads), while accounting for the smaller overall number of reads assigned to complex variants. For the multiplicative model analysis, we retained only complex variants for which both constituent single variants had independently measured click-seq activity scores and unambiguous functional classifications (i.e., excluding single variants classified as possibly no function, possibly decreased function, possibly normal function, or possibly increased function). After applying these filters, 1,186 complex variants remained. To evaluate potential epistatic interactions, we compared the click-seq activity scores of these complex variants to their expected multiplicative scores, calculated as the product of the activity scores for single variant 1 and single variant 2.

### Multinomial downsampling of single variant read counts

To assess the contribution of sampling variability to deviations from the multiplicative model, we performed multinomial downsampling of read counts for 4,863 single missense variants using the empirical sequencing depth distribution of the 1,186 complex variants included in the multiplicative model analysis. Sequencing depth was defined as the total number of reads supporting a variant across the four fluorescence sorting populations within each experimental replicate. For each single missense variant, a pair of target sequencing depths was randomly sampled from the complex variant dataset, conditional on neither target depth exceeding the original sequencing depth of the corresponding replicate. Target sequencing depths were sampled as pairs from the same complex variant, rather than independently for each replicate, to preserve the observed correlation in sequencing coverage between experimental replicates.

Using the assigned target sequencing depths, we simulated the distribution of reads across the four fluorescence sorting populations for each replicate using a multinomial distribution, with probabilities determined by the original relative read counts across populations. Click-seq activity scores were recalculated using the original population-specific normalization factors, fluorescence population weights, and synonymous and nonsense variant normalization parameters. The original read frequency filtering threshold was not reapplied following downsampling because the target sequencing depths were sampled exclusively from complex variants that had already passed their respective read frequency filtering criteria. A single multinomial downsampling simulation was performed for each single missense variant, generating two simulated replicate-specific activity scores that were retained separately rather than averaged.

Downsampled single variant activity scores were plotted against one another across experimental replicates and overlaid with the observed and multiplicatively predicted activity scores of complex variants (Figure 5C). To quantitatively compare the magnitude of sampling variability with deviations from multiplicativity, we calculated the perpendicular distance of each point from the line of equality (*y* = *x*) as |*y* − *x*|/√2. A one-sided Welch’s two-sample *t*-test was performed to assess whether the mean distance for complex variants was greater than that for downsampled single missense variants.

### Construction of complex variant strains for validation

To include complex variants in our study and validate their click-seq activity scores, we constructed a set of complex *CYP2D6* variants for functional testing. This included nine *CYP2D6* star alleles with two amino acid substitutions *in cis* (*CYP2D6*2*, *\*10*, *\*53*, *\*86*, *\*88*, *\*108*, *\*127*, *\*164*, and *\*168*) and their corresponding component single variants. The variant constructs were generated using IVA cloning^25^. Oligonucleotide primer pairs used for each construct are listed in Table S1. Point mutations were introduced via PCR using KAPA HiFi DNA Polymerase and 40 ng of p*GAL1-CYP2D6-HA-CYCter* plasmid as template. PCR products were run on a 1% agarose gel to verify expected band sizes, then cleaned and concentrated using the Zymo DNA Clean & Concentrator kit.

Cleaned products were sent to Plasmidsaurus for sequence verification. Confirmed amplicons were transformed into chemically competent *E. coli* cells (strain: NEB C3019H), and bacterial clones were selected and miniprepped using the QIAprep Spin Miniprep Kit (QIAGEN). Resulting plasmids were sequence-verified again by Plasmidsaurus before being transformed into the same yeast strain used for the click-seq library (YMD4256) using a one-step transformation protocol^26^. Yeast transformants were selected in 5 mL YPD supplemented with 5 µL of 200 mg/mL G418.

### EOMCC assay to validate *CYP2D6* variant activity

To assess the activity of *CYP2D6* variants, we performed the EOMCC (7-ethoxymethoxy-3-cyanocoumarin) fluorescence assay on individual yeast strains expressing each of the nine complex variant star alleles as well as their corresponding single variant alleles. The reference sequence of *CYP2D6* (p.=), an empty vector control, and the catalytically inactive p.C443H variant were included as controls. Because CYP2D6 expression was driven by the galactose-inducible *GAL1* promoter, strains were induced in galactose-containing medium prior to the assay as described above.

Following induction of CYP2D6 expression, strains were harvested in biological triplicate to obtain 0.25 OD₆₀₀ units per well for a 96-well plate. This OD₆₀₀ was selected because RFU slopes for the reference (p.=) scaled linearly with cell input from 0.1-0.5 OD₆₀₀ (Figure S5). Yeast cells were pelleted by centrifugation at 865 × *g* for 3 minutes, washed in 1 mL of pH 8.0 potassium phosphate buffer, and pelleted again. Cells were then resuspended in 100 µL of buffer per intended well. Before initiating the reaction, 2 µL of 100 mM NADPH was added for each intended assay well, and strains were incubated at 37 °C for 20 minutes. Following incubation, 2 µL of 2 mM EOMCC stock was added for each intended assay well, and 100 µL of each strain suspension was dispensed into individual wells of a black 96-well plate. Plates were sealed and immediately transferred to a plate reader, where fluorescence measurements (excitation: 408 nm; emission: 450 nm) were collected every 10 minutes for 2 hours using a gain setting of 100.

CYP2D6 activity was quantified by plotting RFU over time and fitting linear slopes over the 10-50 min interval. Slopes from all reference (p.=) replicates were averaged to generate a normalization factor, defining a normalized reference activity score of 1.0. Activity scores for each strain replicate were calculated by dividing the replicate slope by the pooled reference slope. Final activity scores were calculated as the mean of all replicate-level normalized activity ratios, and 95% confidence intervals were derived from these replicate-level ratios. To assess whether variant activity differed from normal (p.=) activity, two-sided one-sample t-tests were performed against a null activity value of 1, and p-values were adjusted for multiple testing using the Benjamini-Hochberg procedure.

To independently evaluate the multiplicative model using EOMCC activity measurements, the predicted activity score for each complex variant star allele was calculated as the product of the normalized EOMCC activity scores of its two constituent single variants. Predicted scores were compared with experimentally measured complex variant activity scores using Pearson and Spearman correlation coefficients.

Statistical analyses and data visualizations were performed using R (version 4.2.2)^27^.

## Results

### Click-seq characterizes nearly half of all possible CYP2D6 missense variants

We employed the click-seq assay, which was previously developed to assess enzyme activity of *CYP2C9* missense variants^16^, to conduct a deep mutational scan of *CYP2D6* in *Saccharomyces cerevisiae*. After constructing the *CYP2D6* library and transforming it into *S. cerevisiae*, we performed two independent replicates of the click-seq assay. Click-seq utilizes an activity-based probe to measure enzyme activity: once the probe reacts with enzymes present in the yeast cells expressing the *CYP2D6* variants, a fluorophore is introduced that binds to the probe and fluoresces. Yeast cells are then sorted into four bins based on fluorescence intensity using fluorescence-activated cell sorting (FACS), where fluorescence intensity is expected to be proportional to enzyme activity within the yeast cell.

The barcodes associated with each variant were subsequently sequenced in each bin, and variant activity scores were calculated based on the distribution of barcode counts across bins (Figure 1). The bin gates were chosen so that the reference CYP2D6 protein (p.=) would be placed in the bin with the highest fluorescence, allowing us to effectively classify variants into three activity categories based on their enzyme activity: normal function, decreased function, and no function. While the bins were not designed to capture increased function variants, we note that we were able to detect some variants with scores significantly above normal (p.=) (see below). A modified binning strategy could be used to better characterize these variants.

**Figure 1.**
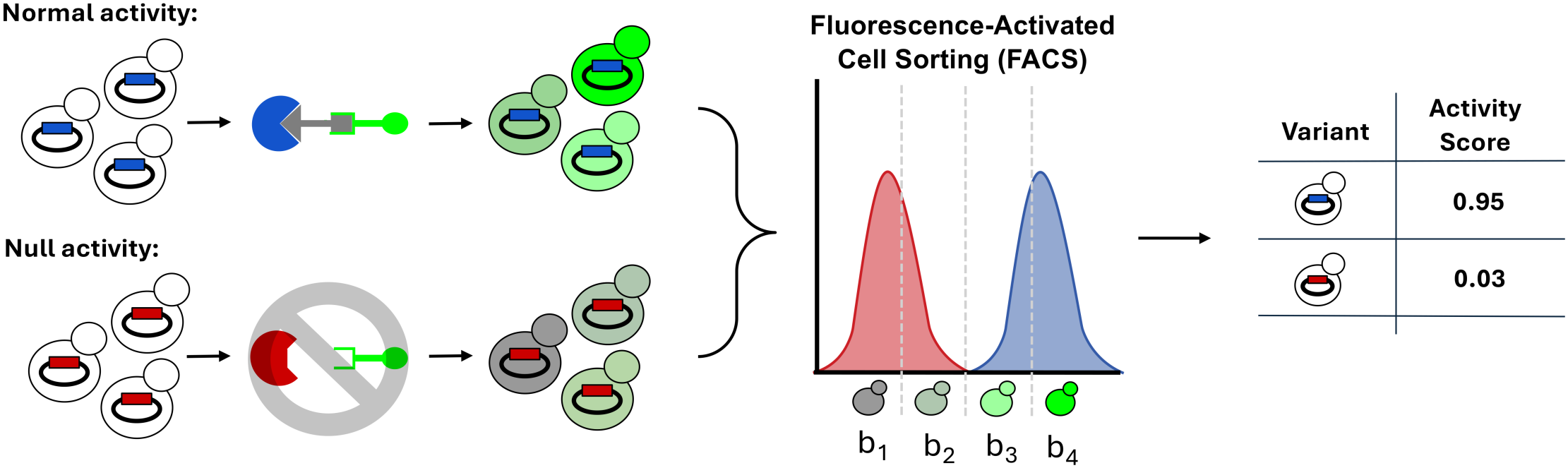
Click-seq workflow. Yeast cells transformed with the *CYP2D6* variant library are labeled with an activity-based probe (gray) that covalently binds catalytically active CYP2D6. Unbound probe is removed by washing, and a fluorophore (bright green) is conjugated to the bound probe via click chemistry. Cells are then sorted by fluorescence-activated cell sorting (FACS) into four bins corresponding to different levels of relative enzymatic activity. Variant frequencies across these bins are used to calculate activity scores (see Methods for details).

To ensure a high-quality final dataset, a scored variant must meet two criteria: it must have been observed in both replicates, and it must have been present at a cumulative frequency of at least 1 × 10⁻⁵ across the four bins in both replicates. These filtering criteria were selected to optimize separation of the synonymous and nonsense activity score distributions (Figure S3). Click-seq replicates were highly correlated (Pearson’s R = 0.812, Figure S2). Finally, variant scores were normalized independently within each replicate relative to the distributions of synonymous and nonsense variants and then averaged across replicates, producing activity scores anchored around 0 (completely non-functional) and 1 (functional, similar to reference CYP2D6 (p.=)). This yielded functional scores for 4,863 of the possible 9,940 missense variants of *CYP2D6*, as well as 112 nonsense, 98 synonymous, and 489 frameshift variants (Figure 2). Variants were then classified by comparing their scores and confidence intervals to control distributions: no function (or possibly no function) if the score and, when required, its confidence interval fell below the 95th percentile of nonsense variants (0.33), and decreased, normal, or increased function (with “possibly” counterparts) based on whether the score and corresponding confidence interval bound fell below the 5th percentile, above the 5th percentile, or above the 95th percentile of synonymous variants (0.74 and 1.30, respectively).

**Figure 2.**
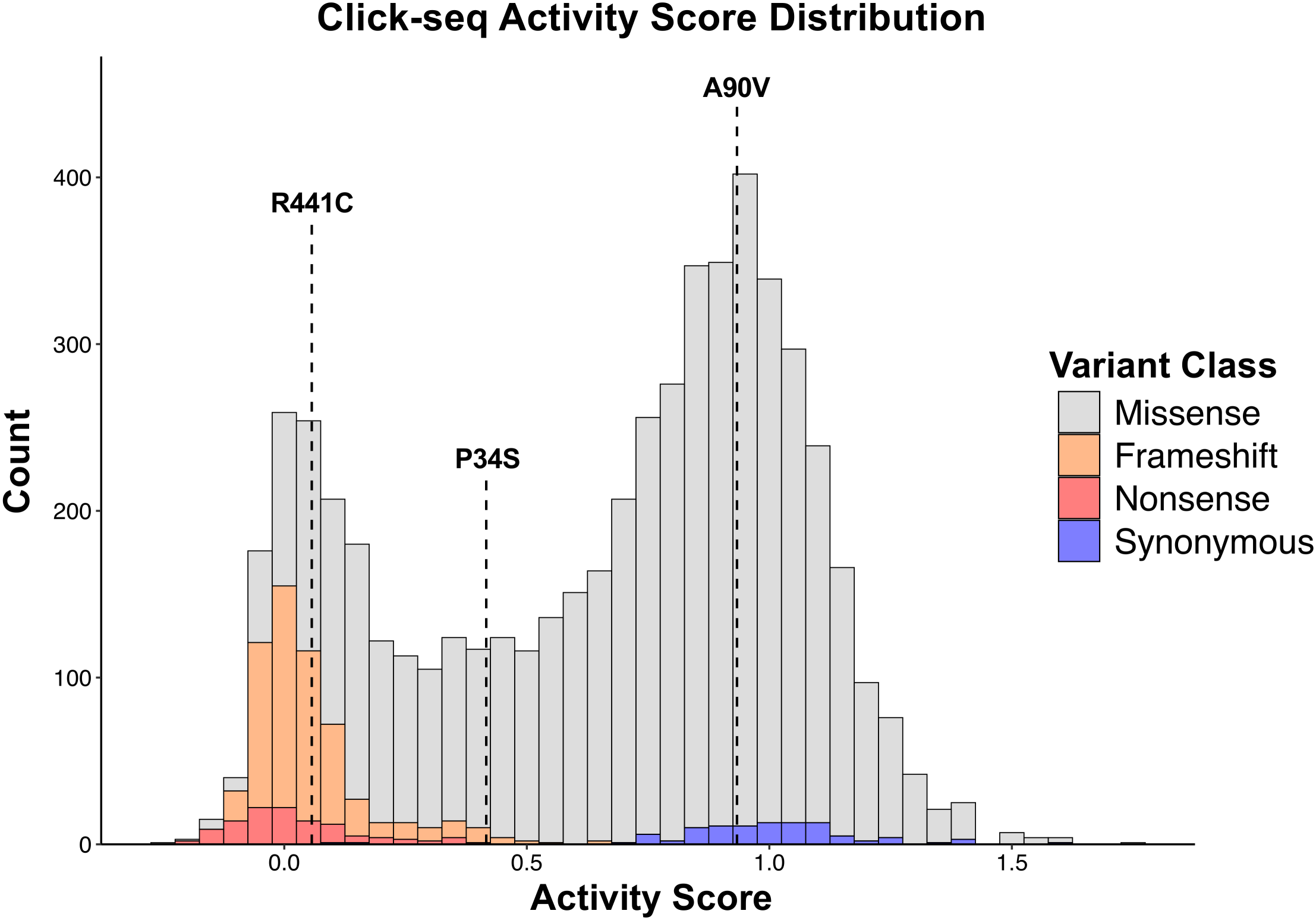
Click-seq activity score distribution of *CYP2D6* variants. Stacked histogram showing the distribution of click-seq activity scores averaged across two biological replicates and colored by mutation class. Synonymous variants (blue) cluster near reference allele activity (∼1), nonsense (red) and frameshift (orange) variants are near zero, and missense variants (gray) exhibit a bimodal distribution. *CYP2D6* variants of known activity (p.R441C, p.P34S, p.A90V) fall within expected activity ranges.

Missense variants exhibited a broad activity score distribution (−0.22 to 1.78). Synonymous variants were generally normal function (0.71 to 1.61), with two low-scoring outliers (p.E130=: 0.13 and p.R25=: 0.12). Nonsense variants ranged from −0.17 to 0.41, and frameshift variants ranged from −0.10 to 0.69. Manual inspection of the two outlier synonymous variants revealed that p.R25= had four associated barcodes, all carrying the same synonymous change, but each sequence also contained deletions within repetitive regions that were missed by our filtering procedure. Similarly, p.E130= had seven associated barcodes, six of which encoded truncated proteins ending at amino acid 490. Therefore, these variants are unlikely to represent true synonymous mutations, but rather sequencing or library construction errors that passed through filtering. Importantly, their rarity highlights the strong separation between the synonymous and nonsense distributions, supporting the robustness of click-seq activity measurements.

Click-seq activity scores were largely consistent with previously established functional classifications of individual *CYP2D6* variants as normal, decreased, or no function^28,29^. To illustrate concordance between click-seq activity scores and established functional classifications, Figure 2 highlights one previously characterized variant from each of the three functional categories: normal, decreased, and no function. *CYP2D6*48* (p.A90V), an established normal function star allele^30^, is also classified as a normal function variant based on our click-seq dataset. p.P34S, a previously characterized decreased function variant^22^ present in several star alleles including *CYP2D6*10*, is also classified as decreased function by click-seq. Lastly, *CYP2D6*62* (p.R441C), an established no function allele^31^, is concordantly classified as a no function variant in our dataset.

### *Mutational sensitivity reveals key structural determinants of* CYP2D6 *activity*

Consistent with CYP enzymes being structurally constrained and highly optimized catalytic machines, mutations at the majority of positions resulted in decreased activity (scores < 1), which is also reflected in the global variant heatmap (Figure 3A-B). To assess CYP2D6’s structural sensitivity to variation, we mapped the mean click-seq activity score across missense, synonymous, and frameshift variants at each residue position onto the CYP2D6 protein structure (Figure 3C-D).

**Figure 3.**
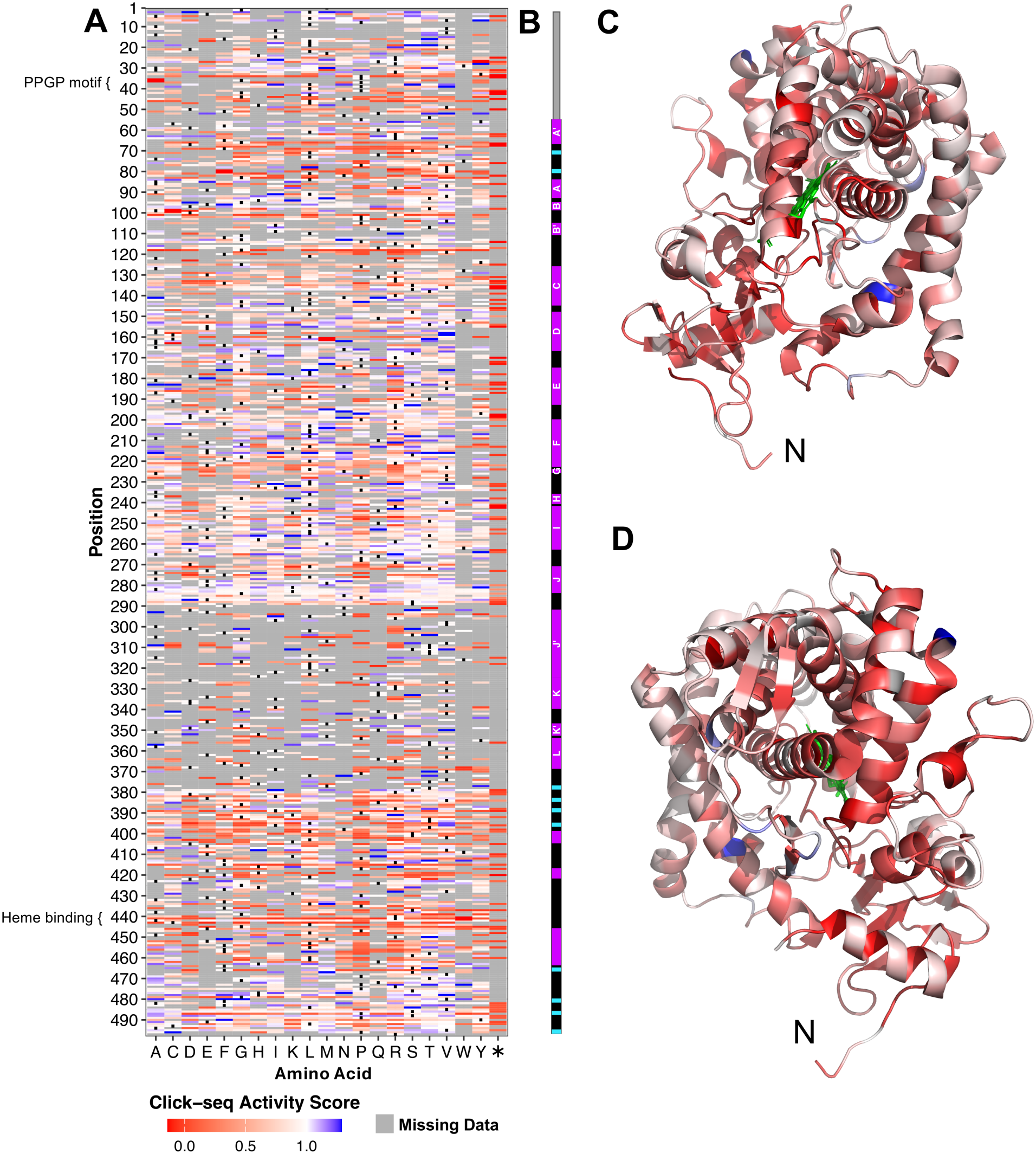
Structural mapping of CYP2D6 click-seq activity scores onto the protein. (A) Heatmap of click-seq activity scores for observed missense and nonsense variants at each position in CYP2D6. Reference sequence amino acids are indicated by a dot, nonsense mutations by an asterisk (*), and missing data are shown in gray. Colors reflect normalized activity relative to reference (white = normal reference activity at 1.0; red indicates decreased function; blue indicates increased function). Two conserved functional elements have been highlighted: the PPGP motif and the heme-binding region. (B) Linear secondary-structure schematic of CYP2D6 derived from the ligand-free crystal structure (PDB: 2F9Q), with α-helices shown in magenta and β-sheets in cyan. (C, D) CYP2D6 crystal structure (PDB: 2F9Q) shown from two orientations and colored by the mean click-seq activity score of missense, synonymous, and frameshift variants at each residue position, with red indicating lower activity and blue indicating higher activity. Residues without activity score data are shown in gray. The heme cofactor is shown in green.

We next focused on positions with sufficient mutational sampling (≥11 missense, synonymous, or frameshift variants per position) to identify residues most sensitive to perturbation (Figure S6). Three of the five lowest-activity positions were residues 443 (0.004), 445 (0.035), and 441 (0.046). This region surrounds Cys443, the conserved thiolate ligand to the heme iron. Since CYP enzymes are heme-thiolate monooxygenases^32^, mutations that disrupt or alter the heme environment are expected to severely reduce catalytic function – consistent with this cluster of low-activity positions adjacent to residue 443.

Another highly sensitive site identified was position 34 (0.128), located within the PPGP motif previously shown to be required for proper CYP2D6 folding^33^. Together, these findings demonstrate that click-seq captures known structural determinants of CYP2D6 function and reveals mutational intolerance at residues essential for heme coordination and proper protein architecture. These data provide a foundation for future investigations into how combinations of variants perturb CYP2D6 structure and enzymatic function.

### *Click-seq recapitulates established functional classifications and characterizes* unannotated CYP2D6 alleles

Comparing our click-seq results to the Pharmacogene Variation Consortium (PharmVar) and the Genome Aggregation Database (gnomAD) provides further support for click-seq’s capacity to capture functional information for *CYP2D6* alleles. PharmVar, a comprehensive database containing allele, functional, and reference annotations for pharmacogenes, catalogs 177 *CYP2D6* core star alleles as of December 17, 2026. Of these, 57 contain a single amino acid substitution, premature stop codon, or frameshift as their defining protein-level consequence, but established functional annotations are available for only 19. Of the alleles with known function, click-seq provides activity scores for 12, all of which are concordant with PharmVar’s annotations (Figure 4A). Among the remaining 38 alleles without established functional assignments in PharmVar, click-seq was able to assign functional classifications to 18. Of these, the majority (13) were classified as normal or possibly normal function, three as decreased or possibly decreased function, and two as no function or possibly no function.

**Figure 4.**
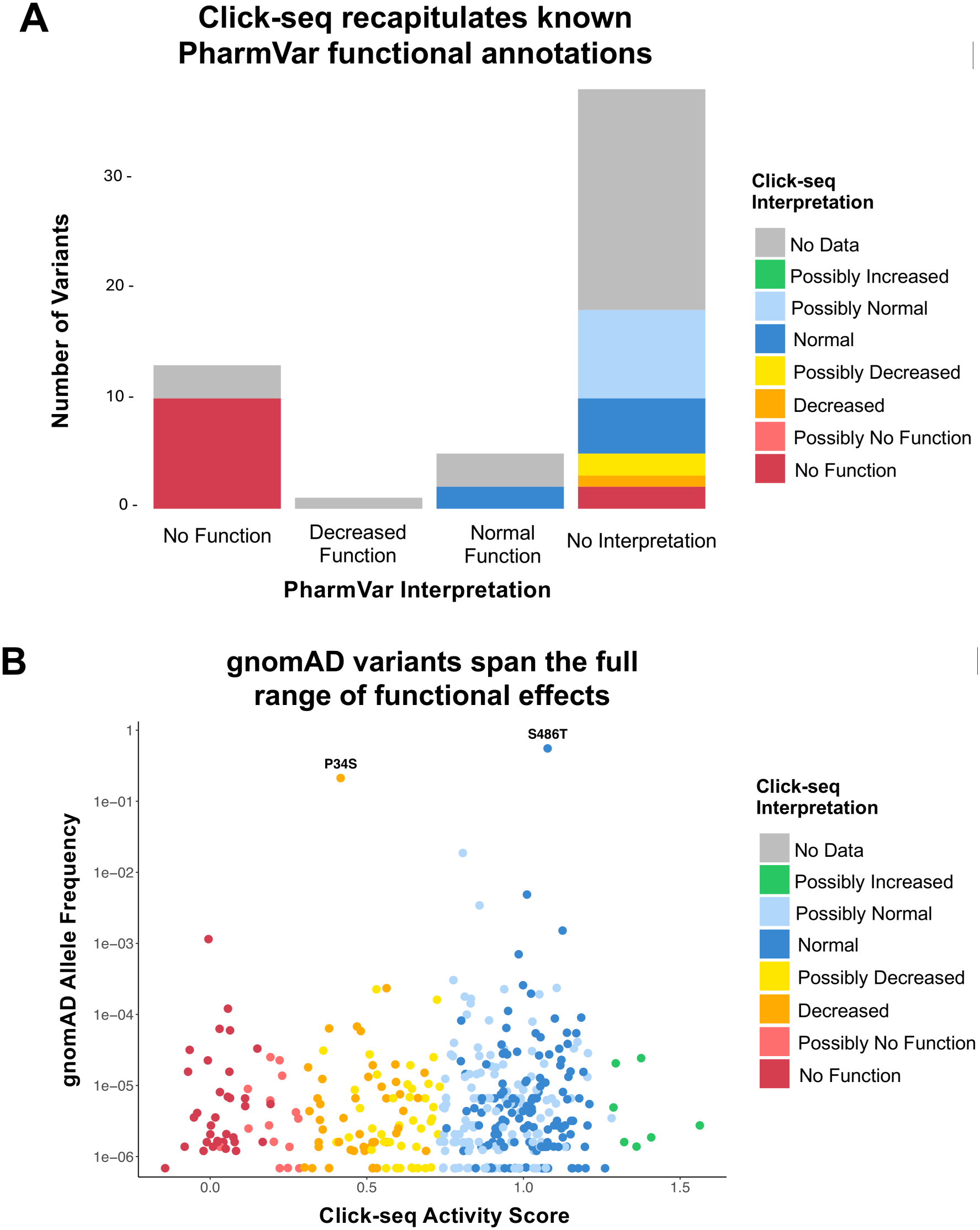
Comparison of *CYP2D6* click-seq activity scores with existing functional annotations and human population variation. (A) Stacked bar plots showing the composition of *CYP2D6* alleles collected in PharmVar, grouped by PharmVar functional interpretation category. Bars are colored by the corresponding click-seq activity class. Gray segments denote PharmVar alleles for which a click-seq activity class could not be assigned. (B) Scatter plot of click-seq activity scores versus gnomAD allele frequencies for *CYP2D6* alleles with available population data. Points are colored by click-seq activity class using the same color scheme as in (A).

We also investigated the frequency of different *CYP2D6* alleles in the general population using gnomAD v4.0.0 (Figure 4B). Unfortunately, gnomAD variants are not phased, so we are unable to report the frequency of complex alleles in the population. Two *CYP2D6* variants occur at high frequency in gnomAD: p.P34S and p.S486T. This is expected, as p.S486T and p.P34S *in cis* comprise *CYP2D6*10*, a common star allele, observed at a frequency of approximately 45% in individuals of East Asian ancestry^11^. The remaining *CYP2D6* variants are present at low frequencies in gnomAD and span the full spectrum of functional classes. We also identified seven variants classified as possibly increased function.

### A multiplicative model captures the functional effects of complex CYP2D6 variants

In addition to the intended single amino acid substitutions, the soft-filtered *CYP2D6* library contained 13,194 mapped barcodes associated with alleles containing two variants *in cis* (Figure S4). Using the filtered version of the barcode-variant map, applying a frequency threshold to achieve comparable library representation to well-measured single variants, and excluding variants containing multi-residue alterations, we retained activity scores for 2,779 complex variants. Of these, 1,186 met the additional filtering criteria for multiplicative model analysis described in the Methods. When plotting the activity score distribution of these 1,186 complex variants, averaged across both click-seq replicates, we observed a bimodal distribution, with the higher peak around an activity score of 1 and a second peak around an activity score of 0 (Figure 5A).

We compared the measured click-seq activity scores of the complex variants to expectations based on the constituent single variants. Previous deep mutational scanning studies have demonstrated that the functional effects of double variants can often be approximated using the product of their constituent single-variant scores^34,35^. First, we calculated a multiplicative expected score for each complex variant by multiplying the click-seq activity scores of its two constituent single variants. This represents the expected complex variant activity under a no-epistasis model. For example, a complex variant composed of a decreased function allele (0.4) and a normal function allele (0.9) would be predicted to have a multiplicative score of 0.36. Across all complex variants, the multiplicative model showed a Pearson correlation of *r* = 0.726 with the click-seq activity scores (Figure 5B), with a mean difference (observed − expected) of −0.078 (*p* < 2.2 × 10⁻¹⁶). Despite a modest tendency to overestimate observed click-seq activity scores, the multiplicative model provides a parsimonious explanation for the overall distribution of complex variant activity scores (Figure 5A-B).

Given the lower sequencing coverage of complex variants relative to single variants, we investigated whether sampling variability could account for the observed deviations from the multiplicative model. We performed multinomial downsampling of read counts for 4,863 single missense variants to sequencing depths representative of the 1,186 complex variants and recalculated click-seq activity scores for each replicate. The observed deviations from the multiplicative model fell within the distribution of variability between downsampled single variant replicates (Figure 5C). Furthermore, the mean perpendicular distance from the line of equality was smaller for the complex variants than for the downsampled single variants (0.155 and 0.209, respectively; one-sided Welch’s *t*-test, *p* ≈ 1). These results suggest that reduced sequencing coverage may contribute substantially to the observed deviations from multiplicativity, providing further support for the multiplicative model as an explanation for complex variant activity.

### *Functional classification of complex CYP2D6 alleles with two single variants using* EOMCC

To further investigate the activity of complex *CYP2D6* variants observed in the human population but not in our click-seq dataset, we generated nine *CYP2D6* star alleles with two amino acid substitutions *in cis*. We assessed activity using a fluorescence-based EOMCC (7-ethyloxymethyloxy-3-cyanocoumarin) assay (Figure 6A). EOMCC is a substrate known to react with CYP enzymes and emit fluorescence. We monitored the fluorescence over 2 hours and calculated the initial rate of fluorescence. This rate was normalized to the strain expressing the reference sequence (p.=), allowing us to compute an EOMCC activity score for each variant.

**Figure 5.**
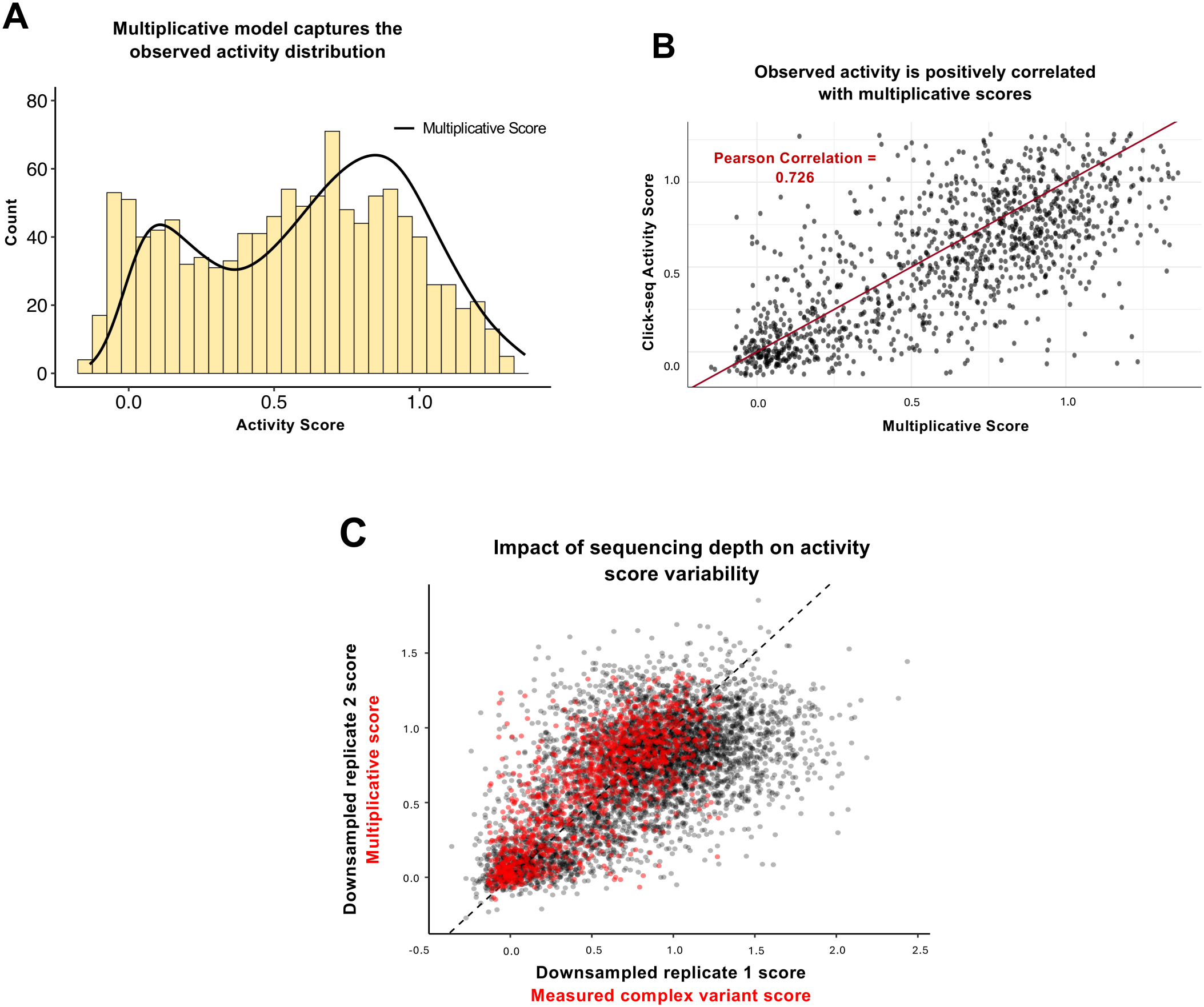
Comparing the click-seq activity scores for complex variants to a multiplicative model. (A) Distribution of click-seq activity scores for complex *CYP2D6* variants with two single variants *in cis*. The expected activity distribution under a multiplicative model, calculated as the product of the two corresponding single variant click-seq scores, is shown as the black curve. (B) Scatterplot of observed click-seq activity scores versus multiplicative scores for all complex variants. (C) Comparison of sampling variability and deviations from multiplicativity. Black points represent replicate-specific click-seq activity scores for 4,863 single missense variants following multinomial downsampling to sequencing depths representative of complex variants. Red points represent observed versus multiplicatively predicted activity scores for 1,186 complex variants. The dashed diagonal line indicates equality. The mean perpendicular distance from the line of equality was 0.209 for the down sampled single variants and 0.155 for the complex variants (one-sided Welch’s *t*-test, *p* ≈ 1).

**Figure 6.**
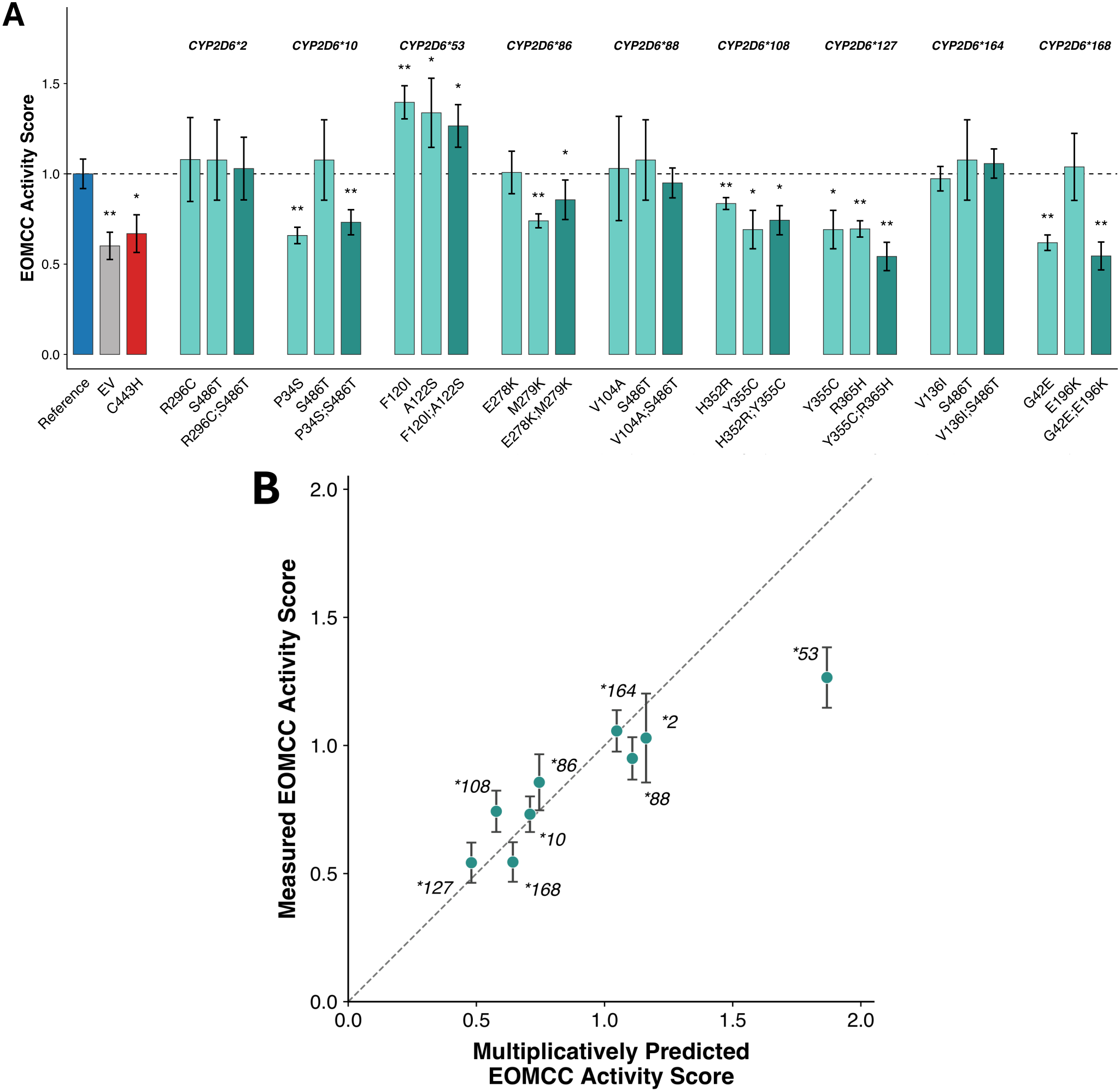
Experimental characterization and multiplicative modeling of individually engineered complex *CYP2D6* star alleles. (A) Bar plots showing the EOMCC activity score (normalized to reference = 1) for each complex star allele (teal) alongside its constituent single variants (seafoam green), compared to the reference sequence (p.=; blue), the catalytically inactive variant p.C443H (red), and an empty vector control (EV; light gray). The dashed horizontal line represents reference activity. Error bars denote 95% confidence intervals from three biological replicates per strain. Significance asterisks indicate Benjamini-Hochberg-adjusted *p*-values from two-sided one-sample *t*-tests comparing replicate-level activity ratios to an activity score of 1 (reference activity): *p* < 0.05 (*) and *p* < 0.01 (**). Measurements for p.S486T and p.Y355C are replotted across multiple star alleles for ease of comparison. (B) Comparison of experimentally measured and multiplicatively predicted EOMCC activity scores for the nine complex star alleles. Predicted scores were calculated as the product of the EOMCC activity scores of the corresponding single variants. The dashed line represents equality between predicted and measured activity. Error bars denote 95% confidence intervals for experimentally measured activity; uncertainty in predicted activity is not shown.

The complex star allele *CYP2D6*10* (p.[P34S;S486T]) has an established decreased-function classification^12^, supported by both *in vivo* and *in vitro* studies^30,33,36^. Our EOMCC assay assigned a score of 0.73 to this complex variant, which is closer to the score for p.P34S (0.66) than that of p.S486T (1.08), the defining amino acid substitution of the established normal function allele *CYP2D6*39*^30^ (Figure 6A). Additionally, the activity scores of *CYP2D6*10* and p.P34S are significantly lower than the normal function score of 1.0 (*p*-value = 0.009 & 0.007, respectively). As expected, the activity of *CYP2D6*10* reflects p.P34S, a known decreased function single variant, while p.S486T, a normal function single variant, does not rescue the function in the complex allele.

Two additional complex star alleles, *CYP2D6*2* and *CYP2D6*53*, are classified as normal function by CPIC, as reported in PharmVar. These assignments are supported by moderate evidence from human pharmacokinetic studies for *CYP2D6*2* and limited evidence from *in vitro* functional studies for *CYP2D6*53*^37^. Our EOMCC measurements were concordant with this classification for *CYP2D6*2*. However, our assays found that *CYP2D6*53* and both of its constituent single variants exhibited significantly increased activity relative to reference. Interestingly, ClinPGx reports that carriers of *CYP2D6*53* may exhibit increased clearance of bufuralol, suggesting that this allele may confer enhanced activity for at least some substrates^30^.

The remaining six complex star alleles lack established clinical function assignments. In the EOMCC assay, neither *CYP2D6*88* nor *CYP2D6*164* exhibited activity that differed significantly from reference. Our findings for *CYP2D6*88* are consistent with previous *in vitro* studies demonstrating comparable intrinsic clearance of fluoxetine to reference^38^. In contrast, *CYP2D6*86*, *CYP2D6*108*, *CYP2D6*127*, and *CYP2D6*168* exhibited significantly reduced activity. Our findings for *CYP2D6*86* are consistent with previous computational predictions suggesting that the M279K substitution adversely affects protein function^39^. The constituent single variants of *CYP2D6*108* and *CYP2D6*127* also exhibited significantly reduced activity, consistent with previous predictions of a deleterious effect for their shared Y355C substitution^40^. For *CYP2D6*168* (p.[G42E;E196K]), an allele first identified in a Māori and Pacific population cohort^41^, the reduction in activity appears to be primarily driven by p.G42E, whereas p.E196K retained reference-like activity. This finding is consistent with previous *in vitro* studies demonstrating reduced catalytic activity of *CYP2D6*71*, an allele defined by the G42E substitution^42,43^.

Given the support for the multiplicative model in our click-seq data set, we sought to determine whether our EOMCC measurements provided similar support for the model. We calculated the predicted EOMCC activity score for each of the nine complex star alleles as the product of the EOMCC activity scores of its constituent single variants. Predicted and experimentally measured EOMCC activity scores were strongly correlated (Pearson r = 0.917; Spearman ρ = 0.900; Figure 6B). The largest deviation from the multiplicative model was observed for *CYP2D6*53*, for which multiplying the activity scores of two increased-function single variants yielded a predicted activity score substantially higher than the experimentally measured score (1.87 versus 1.27). This suggests that the multiplicative model may overestimate the combined effects of increased-function variants in some cases. Nevertheless, the strong correlation between predicted and measured activity scores provides additional experimental support for the multiplicative model.

## Discussion

In this study, we used deep mutational scanning (click-seq) to systematically map *CYP2D6* variant function at scale and extended this approach to evaluate complex alleles, which have historically been excluded from DMS studies. Overall, we generated functional scores for 4,863 missense variants, as well as 112 nonsense, 98 synonymous, 489 frameshift, and 2,779 complex variants containing two single variants *in cis*. We also showed that decreased function variants frequently contribute to reduced activity in complex variant contexts.

Our findings provide further support for click-seq as a scalable platform for functional characterization of CYP enzymes. Click-seq activity scores were highly concordant with existing PharmVar functional annotations, demonstrating the accuracy of this assay for CYP2D6. Although click-seq was originally developed for *CYP2C9*^16^, our work demonstrates that modifying the probe substrate enables this platform to be adapted to additional CYP enzymes, expanding its utility for functional characterization across pharmacogenes.

Among *CYP2D6* star alleles lacking functional annotations in PharmVar for which we obtained click-seq activity scores, the majority were classified as normal or possibly normal function (Figure 4A). Since most individuals across populations are predicted to be normal metabolizers^11^, many previously uncharacterized alleles would be expected to retain near-normal CYP2D6 activity. Consistent with this expectation, most VUSs characterized in this study exhibited normal or possibly normal function. At the same time, our results identified a subset of variants with substantially reduced function, providing experimental evidence that may help refine future interpretation of *CYP2D6* variation.

Comparison of click-seq activity scores with gnomAD allele frequencies further demonstrated that variants spanning the full spectrum of functional effects, including decreased function and no function variants, are present in human populations. Even though these no function variants occur at very low frequencies, their persistence in the population underscore the importance of systematically characterizing rare *CYP2D6* variation and incorporating functional evidence into human genetic resources. Expanding functional annotation of rare pharmacogenetic variants will improve interpretation of *CYP2D6* variation and support future efforts toward more informed genotype-guided prescribing.

Beyond mapping effects of single variants, the unintended alleles with multiple single variants in our library provided a unique opportunity to empirically test predictive models of complex allele behavior. Overall, the complex allele analysis demonstrates that the function of single variants *in cis* is strongly influenced by the lowest-functioning constituent single variant and can be largely recapitulated by a simple multiplicative model. Additionally, the strong correlation between predicted and measured EOMCC activity scores for nine individually engineered complex star alleles provides further experimental support for this model using a distinct substrate. This finding has important implications for pharmacogenomics because experimentally characterizing all possible complex alleles of *CYP2D6* is infeasible. There are approximately ∼44.5 million possible pairwise missense combinations in *CYP2D6* alone, making the space of potential complex alleles extraordinarily large. The ability of a multiplicative model to accurately reproduce the observed activity score distribution suggests that functional measurements from deep mutational scanning datasets of single variants may be sufficient to predict the effects of many uncharacterized complex alleles. As deep mutational scanning datasets continue to accumulate, this framework could substantially expand the number of variants for which functional information is available without requiring additional experimental characterization. More broadly, this analysis also highlights how leveraging errors in DMS libraries can reveal biologically meaningful insights, and supports the feasibility of extending functional pharmacogenomics beyond single variants toward automated interpretation of complex alleles.

We further explored the functional effects of complex alleles using EOMCC to characterize nine *CYP2D6* star alleles with two amino acid substitutions *in cis*. For *CYP2D6*2*, a known normal function variant, the EOMCC activity score was consistent with its established function. However, the EOMCC assay indicated that both p.P34S and *CYP2D6*10* (p.[P34S;S486T]) had activity scores closer to that of the null allele than might be expected for an intermediate metabolizer allele. In contrast, p.P34S received a click-seq activity score substantially higher than the click-seq score of the null allele. One possible explanation for this discrepancy is that measurements of CYP2D6 activity can vary depending on the substrate used to assess enzyme function. Such substrate-dependent effects are well documented for *CYP2D6* and may reflect differences in how specific variants influence the metabolism of different compounds^44–46^. Despite these differences, the comparison between the click-seq and EOMCC assays shows consistent trends: decreased-function variants such as p.P34S exhibit reduced activity across both assays.

Another unexpected result was observed for *CYP2D6*53* (p.[F120I;A122S]). Although PharmVar classifies *CYP2D6*53* as a normal function allele, both the complex allele and its constituent single variants exhibited significantly increased activity relative to reference in our EOMCC assay, consistent with previous *in vitro* studies demonstrating enhanced bufuralol metabolism by *CYP2D6*53*^30,47^. In contrast, *CYP2D6*53* has been shown to exhibit significantly reduced intrinsic clearance of primaquine^43^. Our findings extend these observations to an additional substrate and highlight the substrate-dependent nature of *CYP2D6* variant function, underscoring the limitations of assigning a single functional classification across substrates. Interestingly, the multiplicative model overestimated the EOMCC activity of *CYP2D6*53*. Because the multiplicative model compounds increases in activity when both constituent single variant scores exceed 1, particular caution may be warranted when applying this model to combinations of increased-function variants.

Some limitations should be considered when interpreting these findings. First, substrate coverage is limited: CYP2D6 metabolizes a diverse range of clinically relevant compounds, and discrepancies between the click-seq probe and EOMCC (e.g. for p.P34S) underscore that variant effects can be substrate-dependent; testing additional clinically relevant substrates will help refine activity classifications. Second, our yeast expression system lacks the native human hepatocyte environment, including splicing machinery (precluding assessment of intronic/splice variants such as *CYP2D6*4*), human ER membrane composition, and native codon context (as our template was yeast codon-optimized). Third, because click-seq reports total active enzyme per cell, it cannot decouple reduced catalytic efficiency from protein instability or lower abundance, and our sorting gates were optimized to resolve loss-of-function rather than increased-function variants. Finally, our scan covered roughly half of possible missense substitutions and evaluated pairwise combinations; extending multiplicative modeling to higher-order haplotypes (3+ single variants, such as *CYP2D6*17*) and structural variants remain an important next step.

While additional studies will be needed to establish the clinical relevance of these findings, including validation across multiple substrates and in human populations, this work substantially expands the functional characterization of *CYP2D6* variation. By generating functional scores for thousands of single missense variants and more than one thousand complex variants, which can be incorporated into extant variant classification frameworks^48^, we provide one of the most comprehensive experimental resources for *CYP2D6* variant interpretation to date. Together, these data help address a major gap in *CYP2D6* functional annotation and provide a foundation for future studies aimed at improving the interpretation of increasingly complex pharmacogenetic variation.

## Acknowledgements

We thank J. Armstrong for assistance with optimizing the EOMCC activity assay; E. Mitchell for her invaluable technical, logistical, and laboratory support throughout the project; R. Powell for assistance with primer design for IVA cloning; and all members of the Dunham and Harris labs for their helpful discussions, insights, and feedback throughout this work. Research reported in this publication was supported by the National Institute of General Medical Sciences of the National Institutes of Health (R24 GM115277 and R01 GM132162 to DMF and MJD, R35 GM152106 to DMF, 2R35 GM133428 to KH, and F32 GM143852 to RG), the National Human Genome Research Institute of the NIH (T32 HG000035 to GF, CJA, and RG), the National Heart, Lung, and Blood Institute of the NIH (F30 HL151075 to NAP), and the Bonita and David Brewer Fellowship (to SS and GF). The research of MJD was supported in part by a Faculty Scholar grant from the Howard Hughes Medical Institute. MJD holds the William H. Gates III Endowed Chair in Biomedical Sciences.

## AI Statement

We used ChatGPT (OpenAI, including GPT-6.2) for assistance with analytical planning, development and troubleshooting of analysis code, figure generation, literature review, data curation, and manuscript editing. AI-assisted outputs were reviewed and verified by the authors, who take full responsibility for the contents of the manuscript.

## Data availability statement

Raw sequencing data have been deposited in the NCBI Sequence Read Archive (SRA) under BioProject accession PRJNA1576511. *CYP2D6* variant activity scores and associated sequencing counts are available in MaveDB under accession urn:mavedb:00001334-a-1. Processed datasets and analysis code are available on Zenodo at https://zenodo.org/records/25406919.

