## Supplemental Figures S1-S6 for "Deep mutational scanning of *CYP2D6* characterizes single variants and supports multiplicative modeling of complex alleles"

**A**

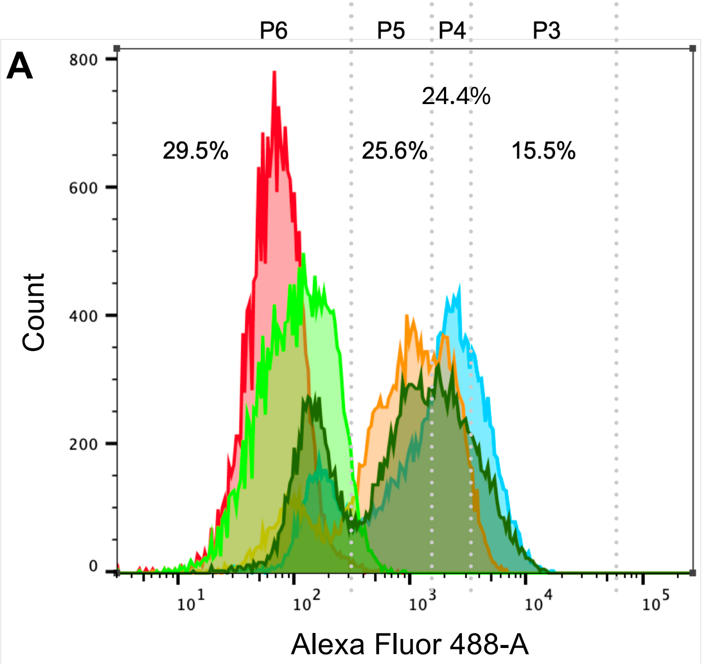


**B**

| Name of bin | % of population | # of sorted cells |
| --- | --- | --- |
| P3 (WT and High) | 15.5 | 4,040,675 |
| P4 (Intermediate 2) | 24.4 | 6,753,754 |
| P5 (Intermediate 1) | 25.6 | 8,060,493 |
| P6 (Null and decreased) | 29.5 | 9,195,347 |

**Figure S1. Choosing fluorescence-activated cell sorting gates for click-seq.** (A) Fluorescence distributions (Alexa Fluor 488-A) for the controls and *CYP2D6* library used to define the click-seq sorting gates. WT cells (blue) are highest fluorescence, intermediate alleles (orange) show reduced signal, the null control (bright green) is low fluorescence, the no-probe control (red) defines background, and the *CYP2D6* mutant library (dark green) spans the full fluorescence range. Dashed vertical lines indicate the gate boundaries used to define P3 (WT/high), P4 (intermediate-2), P5 (intermediate-1), and P6 (null/decreased). (B) Percentage of cells and number of sorted cells recovered in each gate.

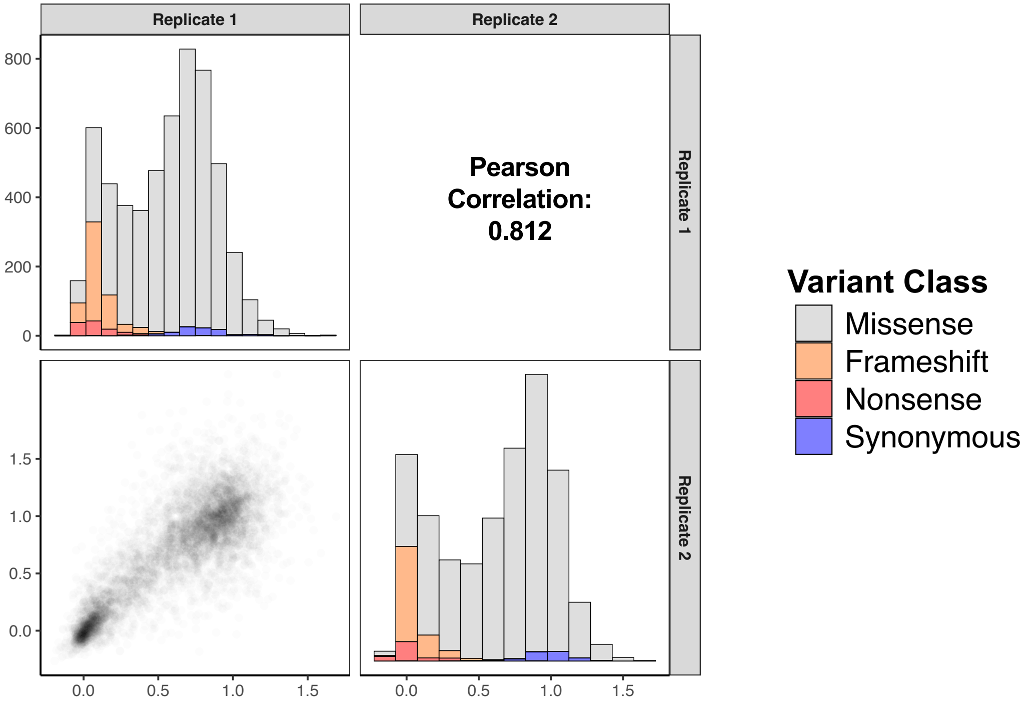


**Figure S2. Comparison between click-seq replicates.** Distributions of click-seq activity scores for replicate 1 (top left) and replicate 2 (bottom right). Synonymous variants are shown in blue, nonsense in red, frameshift in orange, and missense in gray. The bottom left panel shows the correlation between the two replicates, where each point represents a single variant (x-axis: replicate 2 activity score; y-axis: replicate 1 activity score). The Pearson correlation coefficient between replicates 1 and 2 is shown in the top right panel ($r = 0.812$).

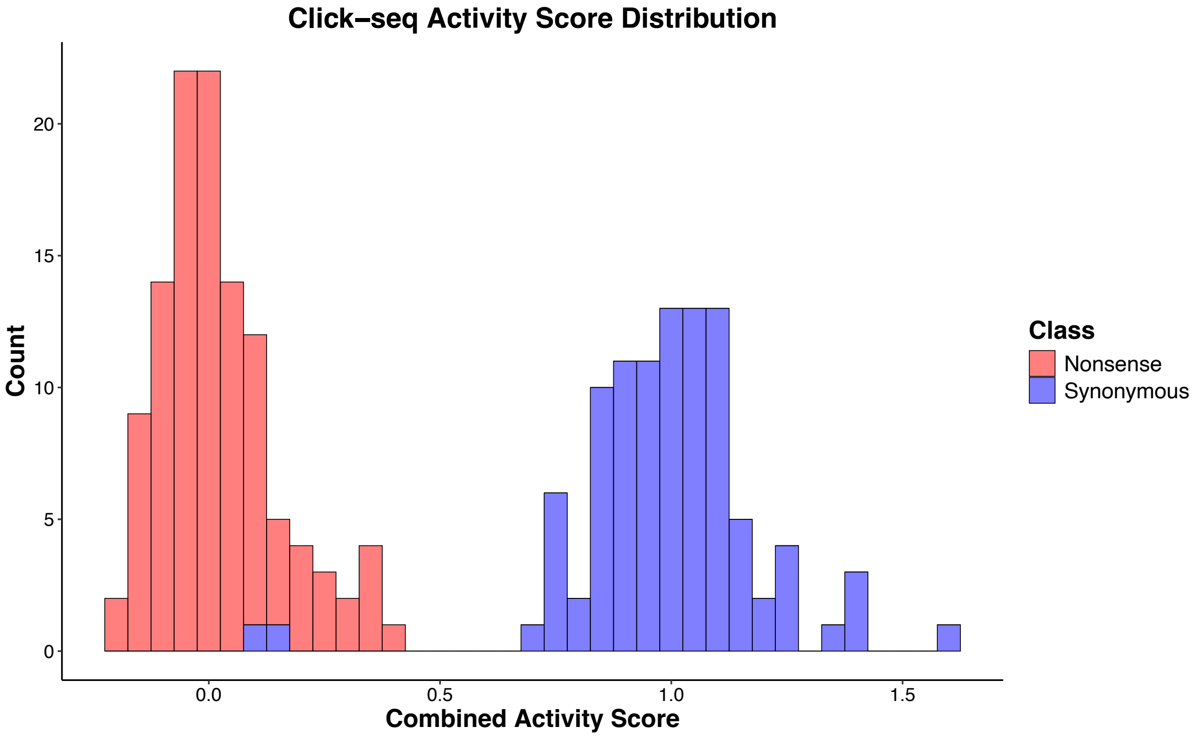


**Figure S3. Synonymous and nonsense activity score distributions.** The distribution of click-seq activity scores for synonymous (blue) and nonsense (red) CYP2D6 variants. The x-axis represents the combined activity score (the average across the two click-seq replicates), and the y-axis indicates the number of variants in each activity score bin.

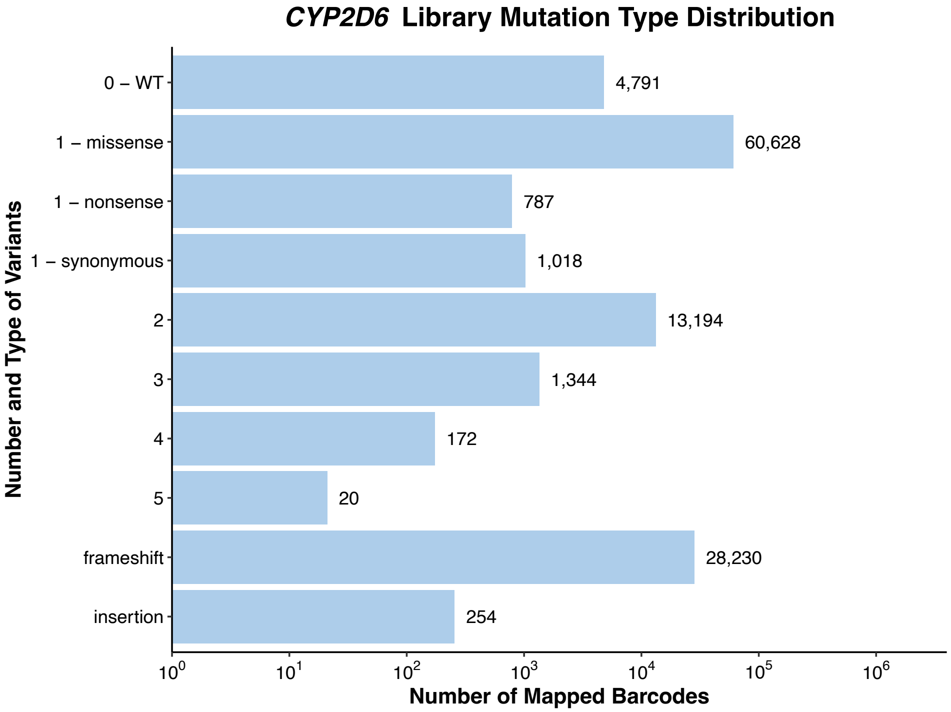


**Figure S4. Composition of variant classes within the *CYP2D6* library.** The distribution of mutation types represented in the *CYP2D6* library. The x-axis shows the number of mapped barcodes associated with each variant class, and the y-axis lists the mutation categories (0-WT, 1-missense, 1-nonsense, 1-synonymous, 2, 3, 4, 5, frameshift, and insertion). Most non-single substitution classes arose due to errors during library construction.

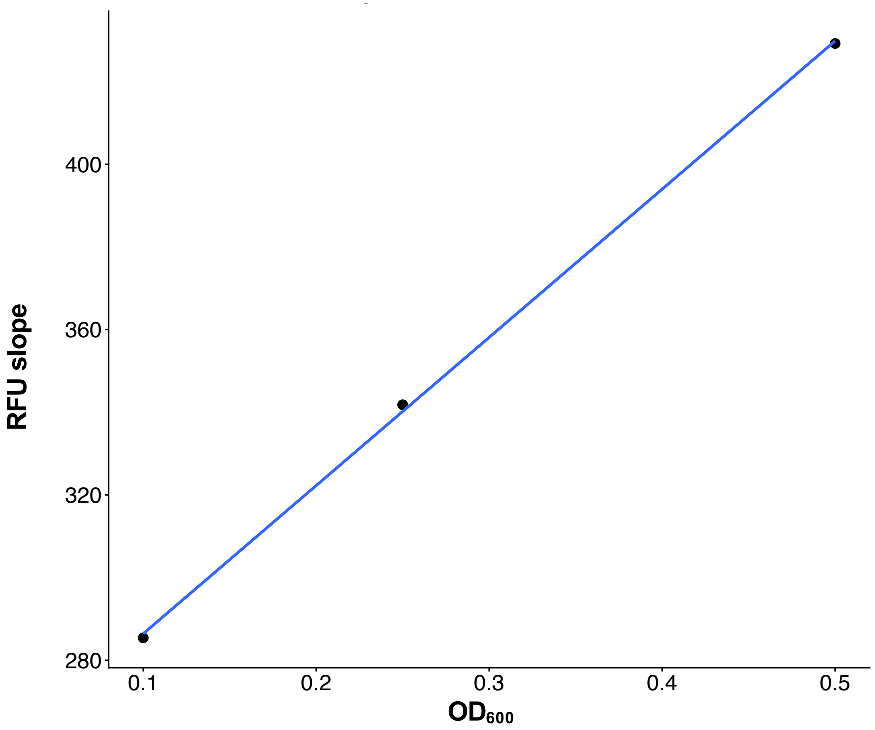


**Figure S5. Relationship between cell density and EOMCC activity in the reference *CYP2D6* strain.** Optical density at 600 nm ($OD_{600}$) is shown on the x-axis, and the rate of change in fluorescence (RFU slope) during the EOMCC activity assay is shown on the y-axis. Slopes were calculated over the 10–50 min interval. RFU slopes increased approximately linearly across the three optical densities shown (0.1, 0.25, and 0.5), supporting the selection of 0.25 $OD_{600}$ for subsequent EOMCC activity measurements.

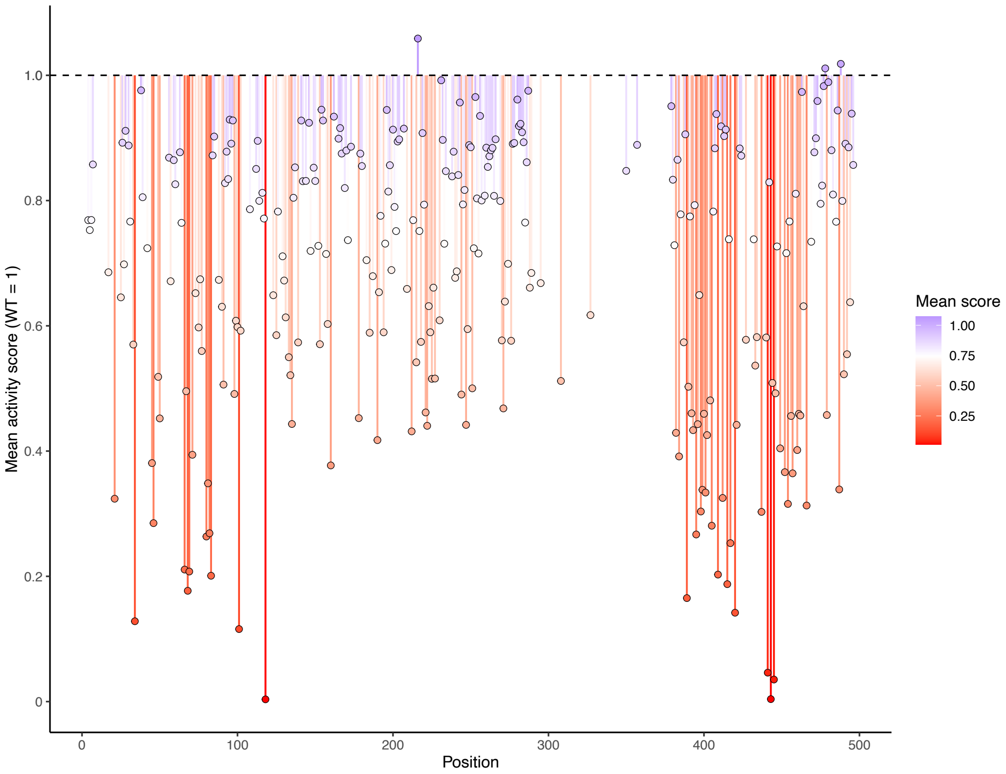


**Figure S6. Mean activity scores across well-represented positions in the click-seq dataset.** Each point represents a CYP2D6 amino acid position (x-axis), and the y-axis shows the mean click-seq activity score across measured missense, synonymous, and frameshift variants at that position. Only positions represented by at least 11 of these variants were included, corresponding approximately to the average number of measured variants per position.
